# A behavioral, pupillometry and EEG dataset from rats performing an auditory–visual attentional set-shifting task

**DOI:** 10.64898/2026.11.28.769918

**Authors:** Saeed Garmkhoo, Javad Ebrahimi, Reza Naghel

## Abstract

Attentional set-shifting tasks ask how an animal discovers that a stimulus feature it has learned to ignore now predicts reward. We describe trial-resolved behavior from 40 male Lister Hooded rats that performed a Go/NoGo set-shifting task while head-fixed on a self-propelled treadmill. In the main task, each trial paired a pure tone with a drifting grating. At each unannounced shift, both tones and both gratings changed. The reward-predictive modality stayed the same in an intra-dimensional shift (IDS) and switched in an extra-dimensional shift (EDS).

The dataset comprises 671,835 trials across 1,134 sessions from 40 rats, including 115 stimulus shifts (63 IDS and 52 EDS). Trial identities, outcomes, and stimulus settings are available for every session. Task-event timestamps are available for 1,085 sessions from all 40 rats, and 45 Hz pupil recordings are available for 657 sessions from 33 rats. In the 645 sessions with both, pupil and event timestamps share an acquisition clock. A single HDF5 file contains the behavioral and pupil data and their summary tables, and accompanying Python and MATLAB scripts illustrate how to load them. We describe the task and file structure, document checks on data conversion, event timing, and stimulus coding, and summarize behavioral performance and stimulus-locked pupil responses. A second record adds 32-channel EEG for 14 of these rats: 355 sessions and 203.9 hours, covering 90% of their released sessions and 36 of their 39 stimulus shifts. Within a session the EEG, event and pupil timestamps come from one acquisition system and share one time origin, allowing direct alignment over continuous intervals with valid timestamps. One EEG session has unequal channel lengths and an incomplete time vector. The data support analyses of learning across repeated rule changes, individual differences in strategy, and how pupil size and cortical activity vary with task events and choices.

## Background & Summary

This dataset, which to our knowledge is the first for this type of experiment to be publicly released, lets other researchers study rule-shift learning and pupil-linked arousal in the same animals, trial by trial, without running new experiments. Cognitive flexibility is often measured with attentional set-shifting. A subject first learns which feature of a multidimensional stimulus predicts reward. It then has to relearn when new stimuli appear, either along the same dimension (intra-dimensional shift, IDS) or along a dimension it had learned to ignore (extra-dimensional shift, EDS). In rats, EDS performance depends on the medial prefrontal cortex [1], parallel to the lateral prefrontal dependence seen in primates [2]. Noradrenergic signaling in prefrontal cortex supports this kind of shift [3, 4].

The locus coeruleus–norepinephrine (LC-NE) system is a strong candidate for regulating the balance between exploiting a known rule and exploring alternatives [5, 6]. Pupil diameter co-varies with LC activity and with cortical arousal more broadly [7, 8], although it is not a one-to-one readout of LC spiking [9]. Pupil size also tracks uncertainty and the speed of belief updating in changing environments [10, 11]. Set-shifting experiments with simultaneous pupillometry are therefore well suited to relate arousal to learning, but such recordings in rodents are rarely shared. And we hope our initiative to share this data gather over four years would encourage other researchers to do the same.

We collected behavioral data from 40 head-fixed rats trained in a Go/NoGo version of attentional set-shifting. Each trial in the main task combined a pure tone with a drifting visual grating, and only one modality was relevant in a given phase. Each rat went through up to four unannounced shifts in a fixed order (IDS, EDS, IDS, EDS). Unlike many earlier designs, the rats were never trained on a rule in the second modality before the first EDS: they had to discover that a modality they had never seen rewarded could carry the reward. Locomotion on the treadmill served as the response, and the pupil recordings tracked the right eye. Fourteen of the rats also carried a 32-channel EEG implant, recorded on the same acquisition system as the behavioral events, and that EEG is released as a companion record.

## Methods

### Animals and ethics

Forty male Lister Hooded rats spent one week with their littermates for acclimatization after arrival. After surgery each rat was housed alone in a Plexiglas cage. The room followed a 12-h light/dark cycle, and all training and recording took place in the dark (active) phase.

All animal procedures were approved by the Ethical Committee of the Ferdowsi University of Mashhad, Iran, under approval number 1401/87630/110. This approval covered the animal surgeries, behavioral training and recordings included in this dataset.

### Surgery

Each rat received a custom head implant combining a chamber and a head post. Anesthesia was induced with 4% isoflurane and maintained at 1.5–2%, adjusted according to physiological monitoring, with the head held by ear bars in a stereotaxic frame. Rats received buprenorphine (0.06 mg/kg s.c.), and enrofloxacin (5 mg/kg s.c.), and lidocaine (0.5%) was injected under the scalp.

After the scalp was opened, the skull was cleaned with 5% H_2_O_2_ and saline and scored in a grid pattern with a bone curette so that a UV-curing primer would bond to it. The implant was fixed onto the primer with UV-curing dental cement, and the surrounding skin was closed with tissue adhesive. Rats recovered for five days, with buprenorphine every 12 h on the first three days and enrofloxacin once a day on all five days, at the doses given above.

### Apparatus

During recordings the rat was head-fixed above a self-propelled treadmill on which it could run. A rotary encoder reported treadmill rotation as an analog angle signal (0–360°) sampled at 32 kHz, from which speed and distance run were computed. Rewards were drops of 10% sucrose solution delivered through a valve (5 µL per drop). An overhead lamp signalled errors; photometer measurements showed that it did not change the light level at the eye.

Auditory stimuli were pure tones synthesized at a 192 kHz sample rate. Visual stimuli were full-contrast drifting gratings covering the visual field. Behavioral events and a timing pulse for every camera frame were logged by a Neuralynx acquisition system, so event and pupil timestamps share one clock.

### Training

Rats were water-restricted during training. They received 8–12 mL of water per day in total, adjusted to body-weight loss, with 48 h of free access to water between restriction periods. Training had four stages:

1. *Habituation:* 20 min of head fixation on the treadmill, with any small movement rewarded by a sucrose drop.
2. *Instrumental stage:* reward for movement was paired with a 0.1 s, 500 Hz tone, and the velocity needed for reward was raised step by step. Sessions ended after 30 min or once 8 mL of sucrose had been consumed.
3. *Go stage:* rats were rewarded for running past a distance threshold during a Go stimulus (auditory or visual) and had to stay still during the inter-trial interval (ITI). Running above a velocity threshold in the ITI triggered a 0.5 s timeout, after which the ITI started again. Stimulus duration and ITI were shortened in steps to their final values.
4. *Go/NoGo stage* (400 trials per session): correct responses to both stimuli were rewarded, and running to the NoGo stimulus caused a 6 s timeout. Once a stimulus in the second, irrelevant modality was added, training continued until more than 85% of responses were correct.

After training, water restriction continued without the 48-h breaks. The Go and NoGo stimuli of the last training stage were the familiar stimuli of the first baseline sessions (see Shift schedule), and their modality was the rat’s initial rule.

### Set-shifting task

In the main task, the inter-trial interval was followed by a stimulus that also served as the response window (Figure 1A).

1. *Inter-trial interval* (0.5–1.0 s): Running above the velocity threshold restarted the interval and was logged as a premature run.
2. *Stimulus and response window.* The tone and grating appeared together. The nominal duration was 1.5 s (1.25 s in 14 sessions across the release). Crossing the running-distance threshold during this window counted as a Go response. All other trials were scored as NoGo responses, including trials with movement below threshold.

**Figure 1:**
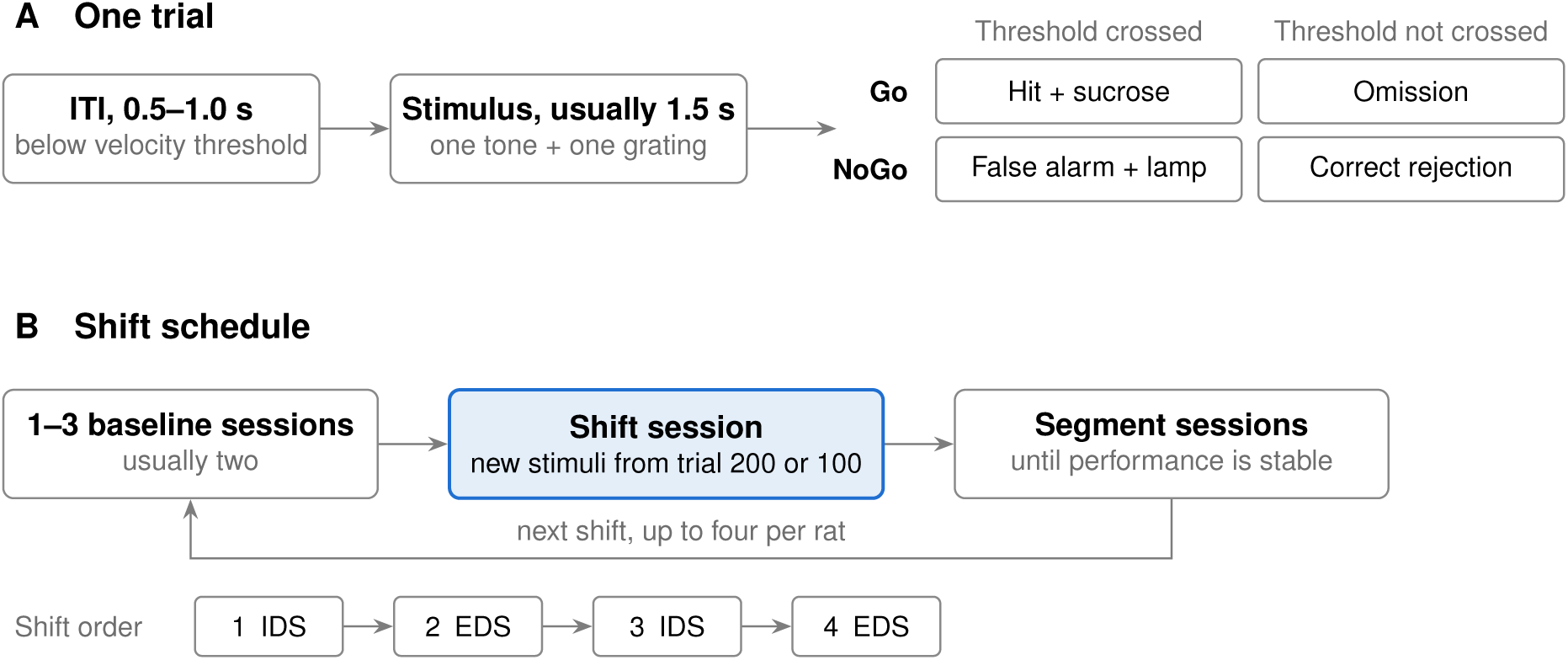
Task design. (A) Each trial began with an inter-trial interval (ITI) followed by a compound stimulus, typically lasting 1.5 s. The trial type and whether the rat crossed the running-distance threshold during the stimulus determined the outcome. (B) One to three baseline sessions preceded the shift session. New stimuli began on trial 200 in 94 sessions and trial 100 in 21 sessions, using 1-based trial numbers. Each rat went through up to four shifts in a fixed order.

Go and NoGo trials were presented in pseudo-random order. Their counts differ by at most one in 1,075 of the 1,134 sessions. In 1,133 sessions, no run of the same trial type exceeds two trials. Each trial ended in one of four outcomes:

- **Hit:** Go response to the Go stimulus, rewarded with sucrose as the threshold was crossed (three valve pulses, 0.5 s apart).
- **Omission:** no response to the Go stimulus.
- **False alarm:** Go response to the NoGo stimulus; the trial ended and the error lamp turned on.
- **Correct rejection:** no response to the NoGo stimulus; not rewarded.

Only one modality predicted reward at a time. For example, a rat could earn reward by running to a 4.7 kHz Go tone, while remaining below the distance threshold during an 8.2 kHz NoGo tone counted as a correct rejection. The concurrent grating was irrelevant in that example. The measured timing of stimuli, responses, rewards and error signals is reported under Technical Validation (Table 8).

### Stimuli

In the main task, two tones (A and B) and two gratings (A and B) defined four possible tone–grating combinations within each stimulus set. All four combinations occurred in each IDS, EDS and baseline session except `sub-123/ses-02`, whose four stored trials included three combinations. In the relevant modality, stimulus A was always the Go stimulus and stimulus B the NoGo stimulus; this holds for every trial in the file. Table 1 lists the values used in the IDS, EDS and baseline sessions.

**Table 1:** Stimulus parameters in the IDS, EDS and baseline sessions (893 sessions). Field names refer to `stimulus_parameters/` in each session group.

| Parameter | Values | Field |
|---|---|---|
| Tone A frequency | 500, 1,531, 4,689, 14,361 or 40,212 Hz | tone_A_frequency |
| Tone B frequency | 16 values between 875 and 64,339 Hz | tone_B_frequency |
| Grating A orientation | 20, 30, 50, 75, 110 or 295° | grating_A_orientation |
| Grating B orientation | 21 values between 90 and 340° | grating_B_orientation |
| Stimulus duration | 1.5 s (1.25 s in 10 of these sessions) | stimulus_duration |
| Audio sample rate | 192 kHz | audio_sample_rate |
| Grating frame count | 25 (operational meaning undocumented) | grating_frame_count |

At each shift, both tone frequencies and both grating orientations changed. In all 28 auditory-rule IDS sessions, the Go tone was lower in frequency than the NoGo tone both before and after the shift. This preserved a possible cue based on relative pitch. The new stimuli were chosen, based on rodent psychophysics, to be easy to discriminate and distinct from the previous set [12–15].

### Shift schedule

Of all sessions, 1,056 (93%) had 600 trials. The overview table gives the number of trials in every session.

After training, each rat performed baseline sessions (Figure 1B), two before 92% of shifts (range 1–3). The baseline sessions before the first shift used stimuli from training. Within the shift session, the first trials with the new tones and gratings were trials 200 in 94 sessions and 100 in 21 sessions. No explicit cue announced the change.

If the newly rewarded stimuli were in the same modality as before, the change was an IDS; if reward moved to the other modality, it was an EDS. Recording continued with the new stimuli until performance had been stable for two sessions, and baseline sessions with the now familiar stimuli preceded every later shift. Rats went through at most four shifts, always in the order IDS, EDS, IDS, EDS: 20 rats completed four shifts, 3 rats three, 9 rats two and 8 rats one. Every rat began with an IDS; 25 rats started with a visual rule and 15 with an auditory rule. Because of the fixed order, the first EDS was the first time a rat could be rewarded for a stimulus in its second modality.

The trial field `shift_segment` records the most recent shift, numbered 1–4 in order of occurrence (0 = before the first shift). The index can also occur in baseline and other protocols. A second version of this index also assigns the baseline sessions, and the pre-shift trials of the shift session, to the upcoming segment. For Table 2 and Figure 2, we selected trials by `shift_segment` within sessions labelled IDS or EDS, preserving their within-rat order.

**Table 2:** Segment lengths for the main task. Session counts include the shift session. Trial counts include only trials carrying the segment index in sessions labelled IDS or EDS.

| Segment type | Segments | Sessions per segment | Trials per segment |
|---|---|---|---|
| IDS | 63 | 2–11 (median 5) | 1,001–6,000 (median 2,400) |
| EDS | 52 | 2–18 (median 6.5) | 935–10,601 (median 3,550.5) |

**Figure 2:**
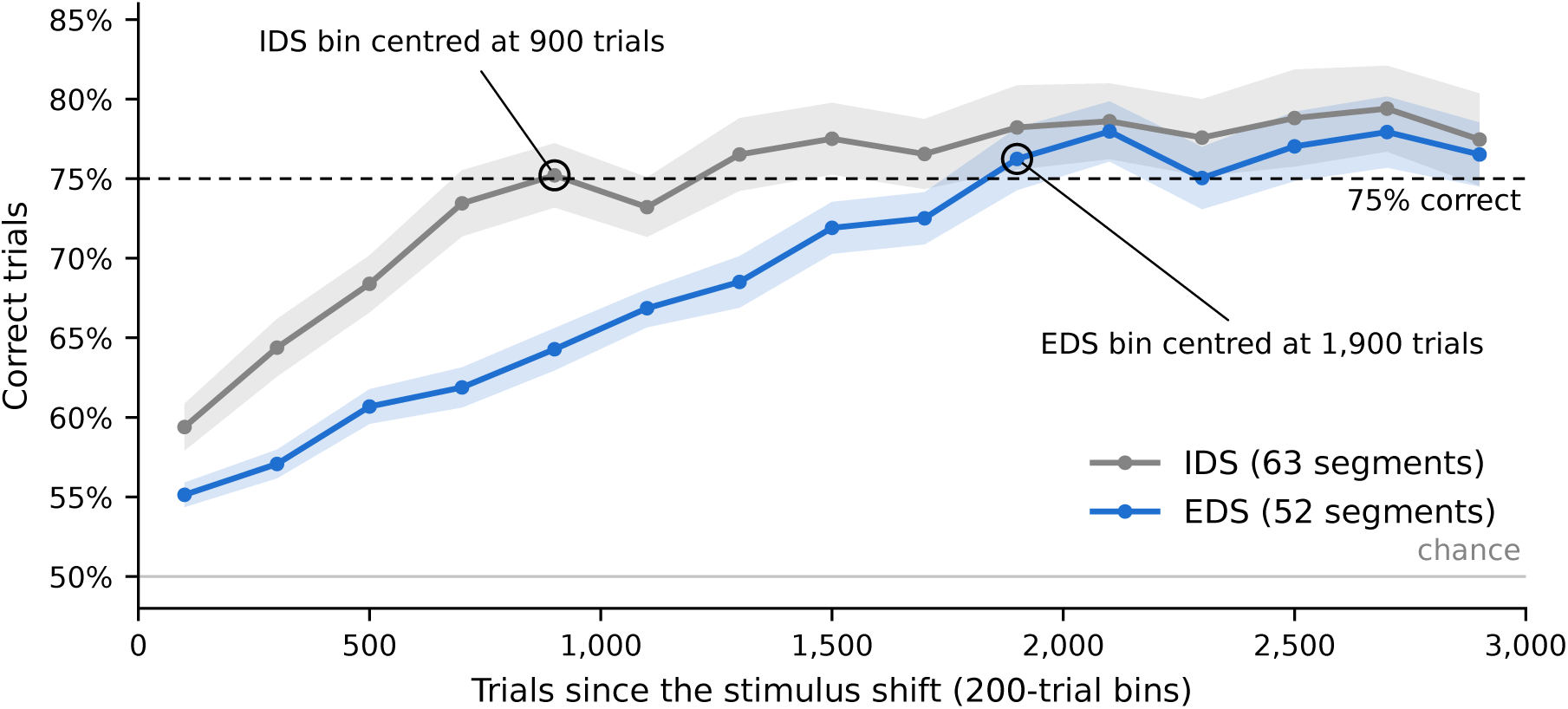
Recovery after a stimulus shift. For each segment, trials with its `shift_segment` index in IDS- or EDS-labelled sessions were grouped into consecutive, complete bins of 200, starting with the shift trial. Lines show mean accuracy across IDS (grey, 63 segments) or EDS (blue, 52 segments), with shading at *±*1 standard error across contributing segments. Circles mark the centres of the first bins with a group mean of at least 75% (900 and 1,900 trials, respectively). Fewer segments contribute to later bins.

### Pupil recording

The right eye was filmed at 45 frames per second under near-infrared light from an LED (Thorlabs M850L3) with collimation optics (Thorlabs COP4-B). The camera was a near-infrared GigE model (Allied Vision G-046B) with a fixed 3.3*×* zoom lens and a 0.25*×* lens attachment (Polytec). Each frame’s timing pulse was logged by the Neuralynx system and provides the pupil timestamps.

Pupil size was extracted offline with custom code. Each frame was blurred with a Gaussian filter and converted to a binary image. Edges and closed contours were then detected and ellipses fitted to them. When no ellipse between a preset minimum and maximum area was found, as during blinks, the frame was left empty (NaN in the dataset). The fitted ellipse gives the pupil size and the position of its centre. The file does not specify physical units for pupil size or position.

Four processed traces accompany the raw trace:

1. `slow_trend`: the estimated slow change in pupil size during the session;
2. `size_detrended`: the pupil size with this trend removed;
3. `size_normalized`: finite samples equal the detrended trace divided by `rat_median` to float32 precision. The scalar is constant within each rat and ranges from 1.11 to 3.99 across rats. The normalized trace has additional NaNs in 644 sessions;
4. `size_smoothed`: smoothed pupil size with missing samples stored as NaN. The release does not document the smoothing filter or sample-rejection criteria.

The normalized trace is entirely missing in one pupil session, and the smoothed trace is entirely missing in three. Check finite-sample coverage for the trace selected for analysis.

### EEG recording

Fourteen rats (IDs 201–214) carried a 32-channel EEG implant with Neuralynx electrodes. EEG was recorded continuously through the behavioral session on the same Neuralynx acquisition system that logged the task events and the camera frame pulses, so the three streams share one clock and one time origin within a session. Recordings are available for 355 of the 395 released sessions of these rats.

The available acquisition records do not specify the electrode model, contact locations, montage, reference and ground, headstage, amplifier, hardware filter settings, input range or voltage calibration. The 32 channel indices identify columns in the EEG array. Their anatomical locations and the physical units of amplitude are unknown.

In 332 sessions from 13 rats, 128 consecutive sampling intervals span 393.216 ms: 103 intervals of 3.125 ms and 25 of 2.853 or 2.854 ms. The mean interval of 3.072 ms corresponds to 325.5208 Hz. The decimation factor is undocumented. Rat 207 has 21 sessions with a uniform 3.125 ms interval (320 Hz). Its remaining two sessions also have a usual interval of 3.125 ms, interrupted by three gaps in session 17 and a single 10 ms interval in session 18. The 317.07 Hz attribute in session 17 is an average across the gaps. Use the timestamps to identify continuous intervals.

### Data Records

The two datasets have separate Zenodo identifiers (see Usage Notes for the access conditions). The behavior and pupil record, 10.5281/zenodo.24063325, contains a single HDF5 data file (1.6 GB), a field reference in `README`.`md`, and Python and MATLAB examples. The EEG record, 10.5281/zenodo.24532279, contains 355 per-session HDF5 files (24.4 GB), packaged as one stored ZIP archive per rat because a Zenodo record holds at most 100 files, together with two session-level tables, its own `README`.`md` and its own examples. All 355 EEG files match a behavioral session by subject ID, session index, protocol and date. These sessions comprise 206,178 behavioral trials. Of the 355 sessions, 336 have event timestamps, 171 have pupil recordings and 159 have both. Each file has 32 channel columns. The 203.9 h of EEG correspond to 6,524 nominal channel-hours, or approximately 6,346 after accounting for absent channels, before adjustment for unequal channel lengths. Each EEG file stores the path of its matching behavioral session. Table 3 summarizes the contents.

**Table 3:** Dataset at a glance.

|  |  |
|---|---|
| Rats | 40 male Lister Hooded rats; IDs 101–126 and 201–214 (201–214 carried EEG implants) |
| Sessions | 1,134 (5–55 per rat, median 32.5) |
| Trials | 671,835 |
| Released date labels | 14 October 2021 to 6 November 2025 (calendar-offset dates) |
| Stimulus shifts | 115 (63 IDS, 52 EDS) |
| Trial outcomes | hits 44.1%, correct rejections 33.2%, false alarms 16.8%, omissions 5.9% |
| Event timestamps | 1,085 sessions |
| Pupil traces | 657 sessions from 33 rats, 45 frames per second (645 sessions also have event timestamps) |
| EEG | 355 sessions from 14 rats (IDs 201–214), 32 channels, 203.9 h; 90% of the released sessions of those rats and 36 of their 39 shifts |
| EEG sampling rate | 325.5208 Hz in 332 sessions. Rat 207 has 21 uniform 320 Hz sessions and two sessions with gaps. |

**Table 4:** Baseline protocols and median accuracy across sessions, calculated from trials/is_correct.

| Protocol | Sessions | With events | With pupil | Median accuracy |
|---|---|---|---|---|
| IDS_BL_Easy | 116 | 109 | 68 | 91.25% |
| IDS_BL_Hard | 4 | 4 | 1 | 74.5% |
| EDS_BL_Easy | 59 | 58 | 39 | 92.5% |
| EDS_BL_Hard | 56 | 55 | 27 | 74.0% |

### File layout

Sessions are stored as one group per rat and session, numbered in acquisition order within each rat. Two overview tables at the top level let users select sessions without opening them. Columns within each table are one-dimensional datasets of equal length in the same order. File attributes give the title, version, creation date, number of subjects and sessions, pupil frame rate, time units and the calendar offset.

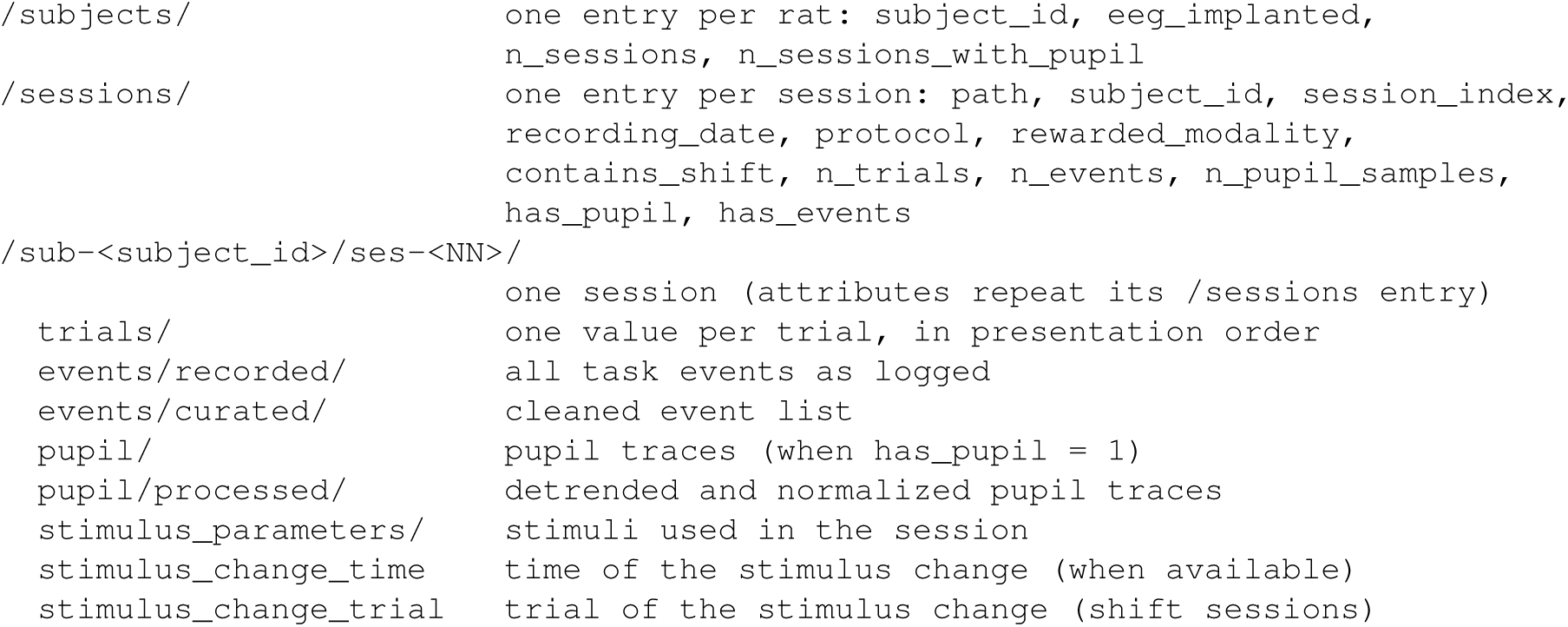

The EEG record is organized as one file per session, named by the same subject and session indices:

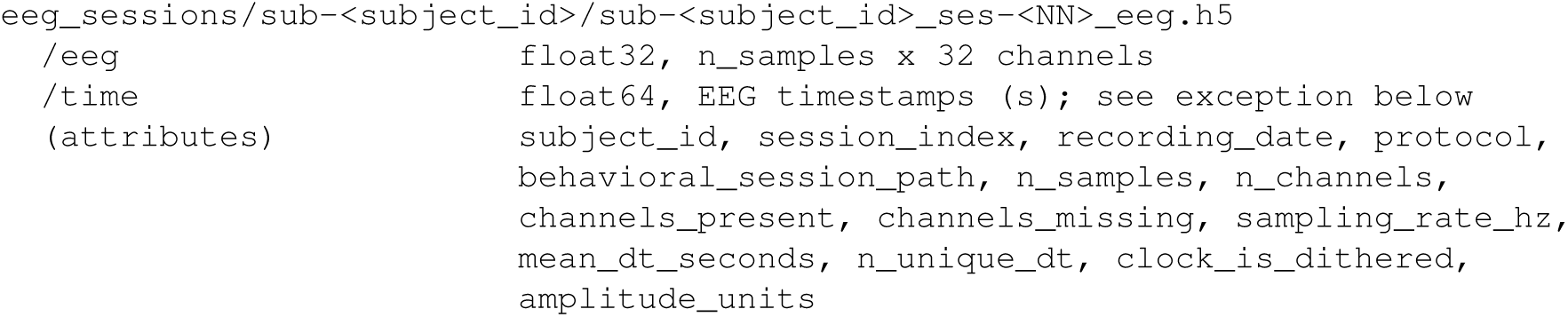
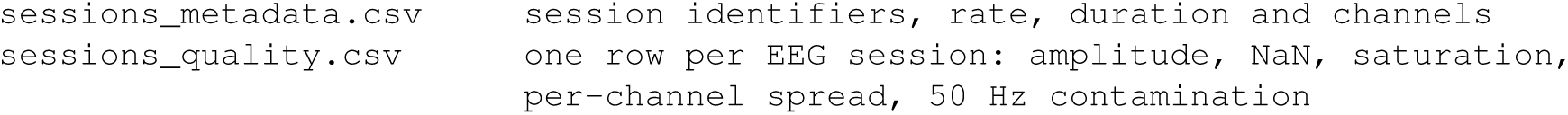

Session numbers are not contiguous in the EEG record: a rat with EEG in 23 of its 50 sessions keeps the original numbering, and sessions without EEG are simply absent. Absent channels are stored as `NaN` and listed in `channels_missing`. In 354 files, each EEG row has a timestamp. In `sub-207/ses-17`, the EEG array has 685,702 rows and the timestamp vector has 685,461 entries. The recorded channel lengths range from 682,901 to 685,702 samples. Trimming the longer array to the timestamp count does not establish correspondence between channels across gaps.

### Session types

The `protocol` attribute shows the session labels. There are 295 `IDS` and 363 `EDS` sessions, of which 63 and 52, respectively, contain a shift (`contains_shift` = 1). The 235 baseline sessions have four labels, with the prefix naming the intended upcoming shift. Twelve EDS baseline sessions have no subsequent shift for that rat in the release. Among visual-rule baseline sessions, the shortest angular separation between the stored grating orientations was 70° in all 94 Easy sessions and 9–48° in the 33 Hard sessions. Auditory-rule separations were about 0.81 octaves in Easy sessions and 0.04–0.81 octaves in Hard sessions.

### Fields

Table 5 summarizes the fields of each session group and Table 6 the event labels.

**Table 5:**
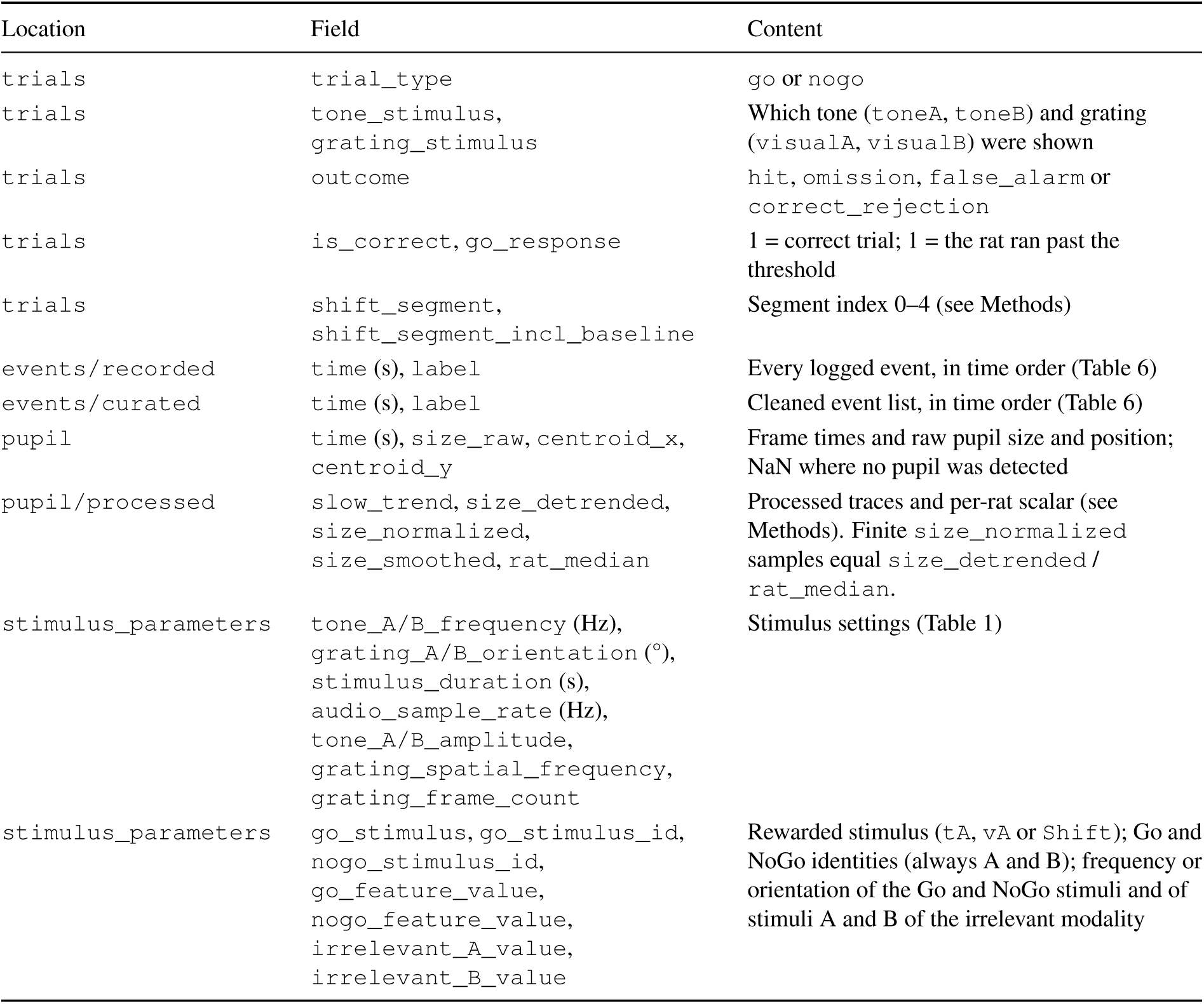
Fields of a session group.

**Table 6:** Event labels in events/recorded and events/curated.

| Label | List | Meaning |
|---|---|---|
| stimulus_onset | recorded | Stimulus onset, Go or NoGo not specified (occasionally also in the curated list) |
| go_stimulus_onset, nogo_stimulus_onset | curated | Onset of a Go or NoGo stimulus |
| go_response | both | The rat crossed the distance threshold during the stimulus |
| premature_run | both | Running above the velocity threshold during the ITI |
| reward_pulse | recorded | One pulse of the reward valve |
| reward | curated | One reward; its valve pulses merged into one event at the time of the first pulse |
| reward_pulse_at_premature_run | curated | A valve pulse logged within 20 ms of a premature run; not counted as a reward |
| error_lamp_on | both | Error lamp switched on |

The curated list differs from the recorded list in five ways, measured in the 860 IDS, EDS and baseline sessions with event timestamps:

1. stimulus onsets are split into Go and NoGo onsets;
2. the valve pulses of each reward are merged into one `reward` event at the time of the first pulse;
3. `reward_pulse_at_premature_run` flags valve pulses that coincide with a premature run;
4. the first premature run of each ITI is kept, and so is, with 29 exceptions, every premature run that coincides with a flagged valve pulse; the other premature runs, all of them repeats within an ITI, are removed;
5. error-lamp events that follow a go response or a flagged premature run are kept; those that follow other premature runs are removed.

Every logged go response in the recorded list for those 860 sessions appears in the curated list. The counts describe the released event arrays.

### Shift sessions

Several fields of the 115 shift sessions (contains_shift = 1) refer to both stimulus sets:

- `rewarded_modality` gives the rule before the shift. After an IDS the same modality stays relevant; after an EDS the other modality is relevant.
- The four frequency and orientation fields hold two values: the first for the stimuli before the shift, the second for those after it.
- `go_stimulus` and the four feature-value fields read `Shift`.
- `stimulus_change_trial` is the 1-based index of the first trial with the new stimuli (200 in 94 sessions and 100 in 21). Subtract one for Python indexing. `stimulus_change_time` is present in 110 shift sessions.
- `shift_segment` changes at that trial.

Trials appear in presentation order. Use the curated typed-onset sequence and the trial-type sequence to verify one-to-one alignment before matching events to trials.

### File format

Table 7 lists the technical properties of the data file. Each session can be read on its own; the pupil traces of one session take a few megabytes in memory.

**Table 7:** Technical properties of rat_set_shifting_behavior_pupil.h5.

|  |  |
|---|---|
| Format | HDF5 with superblock version 0. Verified with HDF5 1.14.6 and h5py 3.16.0 / HDF5 2.0.0. |
| Written with | h5py 3.16.0 and HDF5 library 2.0.0 |
| Size | 1,626,878,851 bytes; 8,160 groups and 39,204 datasets |
| Compression | gzip level 4 with byte shuffle on chunked arrays longer than 2,000 elements; shorter arrays uncompressed |
| Numeric types | pupil traces float32; all times float64; trial flags and segment indices uint8; counts and IDs integers |
| Text | variable-length UTF-8 strings |
| Time base | seconds on the acquisition clock of each session; comparable only within a session |
| SHA-256 | bcf7c1e7238cb1fc264f3583e7ff66a78cc683d0b60234ecb6cc5403e8a385e1 |
| MD5 | 0c7414656a832a0e1325a79f030bcc18 |

### Technical Validation

We checked the conversion against source recordings and examined stimulus coding, trial and event alignment, behavioral performance and pupil responses.

### Conversion

We compared every released field with the original MATLAB files for 73 sessions: 70 drawn at random plus three with known irregularities. Trial labels, outcomes, event times and pupil timestamps were identical. Pupil traces agreed within the rounding of 32-bit storage (relative difference below 10*^−^*^6^). A scan of all names, attributes and text fields confirmed that no original animal identifier remains in the file.

### Trials and events

The trial-level response fields are consistent in all 671,835 trials. Every hit and omission falls on a Go trial and every false alarm and correct rejection on a NoGo trial. `is_correct` and `go_response` agree with `outcome` throughout. The 49 sessions with `has_events` = 0 have empty event arrays. Among the 1,085 sessions with event data, nine have fewer typed stimulus onsets than trials. A further nine have matching typed-onset sequences but timestamped go responses that disagree with trial response flags. The other 1,067 sessions pass both checks.

In the 860 IDS, EDS and baseline sessions with event timestamps, all 308,952 recorded go responses appear in the curated list. Of 330,664 recorded premature runs, 70% are kept; each removed one followed an earlier premature run in the same ITI, a median of 1.14 s later (5th–95th percentile 0.78–1.50 s). Of 785,030 recorded valve pulses, 118,174 (15%) coincide with a premature run and are flagged in the curated list. The number of curated rewards (222,295) is within 0.3% of the number of hits (221,721).

### Stimuli

In every trial of the file, the Go stimulus is stimulus A of the relevant modality, where the relevant modality is `rewarded_modality`, switched to the other modality after the stimulus change of an EDS session. In 112 of the 115 shift sessions, the stored before and after values of all four stimuli equal the values of the preceding and following session.

### Task timing

Table 8 summarizes timing from the recorded events and gives pupil recording duration for all sessions with pupil data. Go responses followed stimulus onset by about 1 s, the first valve pulse of a reward followed the go response by 16 ms, and the error lamp followed a false alarm or a premature run within about 0.1 s. The interval between successive stimulus onsets was longer after hits and false alarms than after correct rejections and omissions.

**Table 8:**
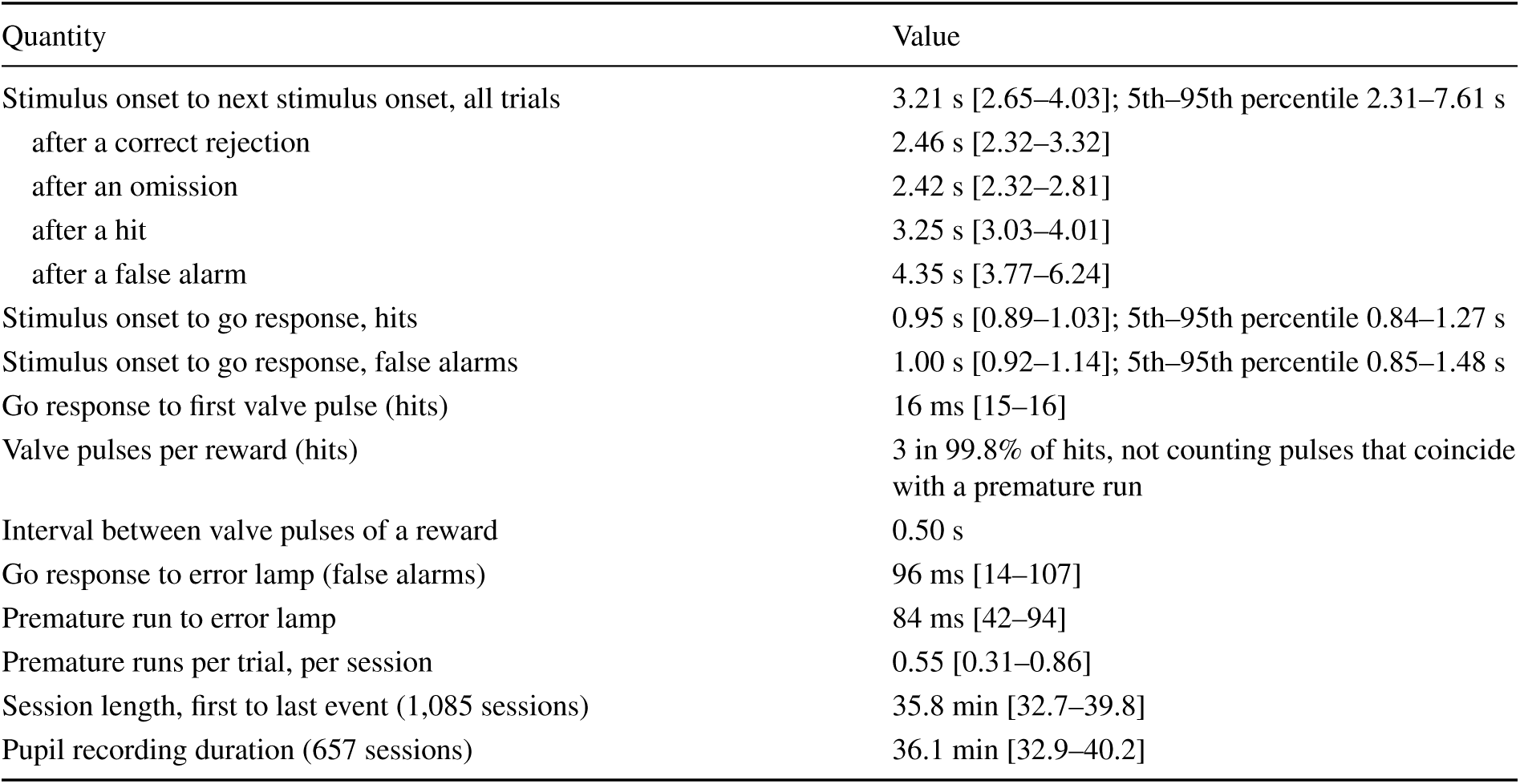
Measured task timing: median, with interquartile range in brackets unless stated otherwise.

### Behavior

Over all 671,835 trials, 44.1% were hits, 33.2% correct rejections, 16.8% false alarms and 5.9% omissions. Rats performed well on familiar stimuli. In the baseline sessions before a shift, the median session was 89.5% correct, with a hit rate of 96.2% and a false-alarm rate of 14.7%. In the first 200 trials after a shift, performance fell to 59% correct (IDS) and 55% (EDS) on average and then recovered (Figure 2). In the sessions labelled IDS and EDS, the median hit rate stayed at 94% and 92%, whereas the median false-alarm rate rose to 32% and 41%.

Recovery was slower after an EDS than after an IDS in these descriptive summaries. The shifts followed a fixed order, the first EDS also introduced reward-relevance of the second modality, and some rats contributed multiple segments. Shift type, prior training history and session selection therefore need to be considered when comparing learning rates [1].

### Pupil

Frame timing was regular. The median interval between frames was 22.2 ms (45 Hz) in every session, at least 99.5% of intervals lay between 20.5 and 24 ms, and no gap exceeded 40 ms. The pupil recording of a session lasted a median of 36.1 min. In each session with pupil data and stimulus onsets, at least 99% of the logged onsets fall within the pupil recording. Pupil detection failed in a median of 0.8% of frames per session (interquartile range 0.4–1.7%).

Pupil size varied with trial outcome (Figure 3). We aligned the normalized pupil trace to each stimulus onset, subtracted the mean of the 0.5 s before onset, and averaged within sessions and then across sessions. All outcomes show a brief constriction peaking about 1 s after onset. Between 1 and 2 s after onset the mean baseline-corrected pupil size was larger on trials in which the rat crossed the running-distance threshold (hits *−*0.06, false alarms *−*0.19, in units of the rat’s median pupil size) than on trials in which it did not cross that threshold (omissions *−*0.27, correct rejections *−*0.32). Larger pupils during locomotion are well documented in rodents [16, 17].

**Figure 3:**
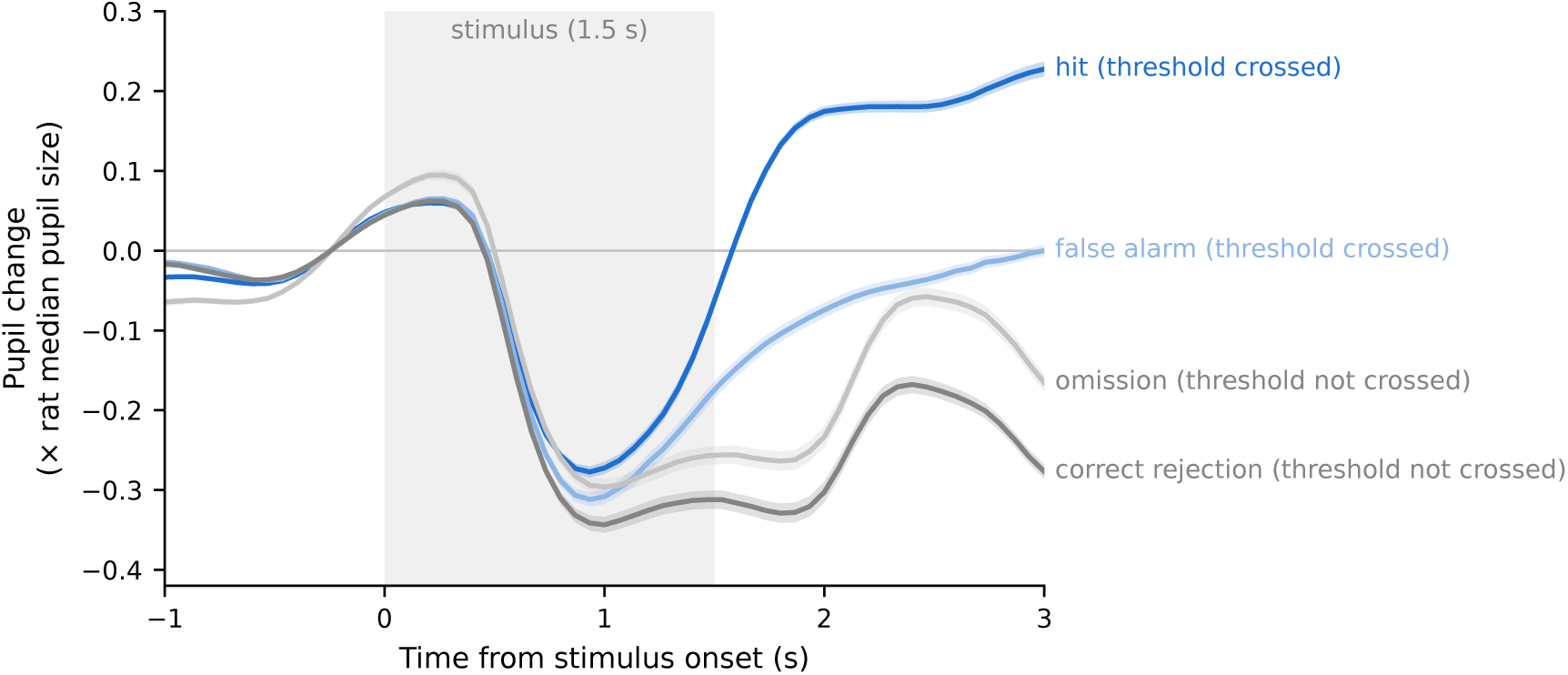
Stimulus-locked pupil responses by trial outcome. Normalized pupil size aligned to stimulus onset, baseline-corrected with the 0.5 s before onset, averaged within sessions and then across sessions (hits and correct rejections 637 sessions, false alarms 620, omissions 395). Shaded bands show *±*1 standard error across sessions; the grey area marks the usual 1.5 s stimulus window. Response labels refer to the running-distance threshold.

### EEG

The conversion from the original per-channel files applied no filtering, resampling, re-referencing or reordering. The released arrays were verified bitwise against `float32` of the source, channel by channel, for a sample of sessions that included every irregular case; the timestamps are carried over unchanged in `float64`.

We compared the start and end timestamps of every EEG recording with its companion streams. The first EEG timestamp lay within 0.484 ms of session zero in all 355 files. In the 336 sessions with events, the final recorded event preceded the final EEG timestamp by 1.009–7.721 s. Across the 171 pupil sessions, the final pupil frame ranged from 0.544 s before the final EEG timestamp to 14.741 ms after it. In 12 sessions the last pupil frame extended beyond the EEG by one frame or less.

In `sub-207/ses-17`, successive EEG timestamps were separated by 16.003, 1.003 and 2.816 s at three points. Two recorded behavioral events and 892 pupil frames fell inside these gaps. The channel-length mismatch prevents reliable alignment across channels in this session. We recommend excluding it from event-locked and spectral analyses unless channel-specific timing can be reconstructed. In `sub-207/ses-18`, exclude epochs that cross the 10 ms sampling interval.

Averaging the 32 channels across trials and sessions, time-locked to stimulus onset, gives a sharp deflection about 50 ms after onset on both Go and NoGo trials and a large Go-only deflection that begins about 0.95 s after onset (Figure 4A). That latency matches the median stimulus-to-response latency measured independently from the event timestamps (0.95 s for hits, Table 8), which is what correct alignment predicts.

**Figure 4:**
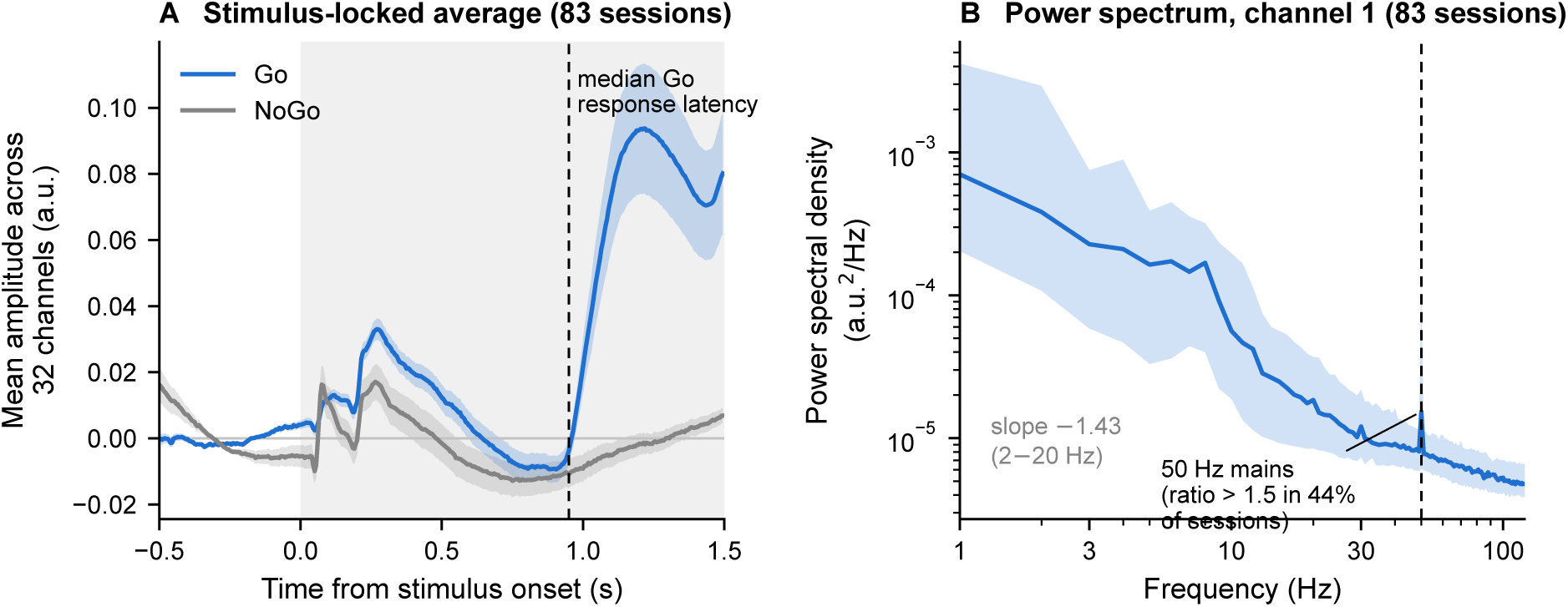
EEG technical validation. (A) Stimulus-locked average across the 32 channels, baseline-corrected on the 0.5 s before onset, averaged within sessions and then across 83 sessions with complete channels; shading shows *±*1 standard error across sessions and the grey area the usual 1.5 s stimulus window. The dashed line marks the median Go response latency measured from the event timestamps. (B) Median power spectrum of channel 1 across the same sessions, with the interquartile range shaded. The dashed line marks 50 Hz.

The power spectrum falls with a log-log slope of about *−*1.4 between 2 and 20 Hz and about *−*0.65 between 45 and 120 Hz. Mains interference varies across sessions. The spectral measurements do not establish the acquisition or notch-filter settings. Taking the power at 50.00 Hz over the median power in the surrounding band, 156 of 355 sessions (44%) exceed a ratio of 1.5, 85 (24%) exceed 10 and 4 exceed 100, with a maximum of 9,444. The split is close to clean by subject: rats 201–205 have median ratios of 1.00–1.06 and never exceed 4.3, whereas rats 206–214 have median ratios between 2.5 and 36.6. It also tracks recording period: the most affected subject (rat 207, median 36.6) contributes the earliest sessions in the dataset, the next cohort (rats 208–212) has medians of 4.1–27.9, and the least affected subjects are among the most recently recorded. Whether this reflects a change of rig, room or shielding is not recorded. The per-session ratio is released in `sessions_quality`.`csv` so that affected sessions can be identified and notch-filtered.

Amplitude units and gain settings are undocumented. Observed amplitude ranges are about *±*0.80 for most subjects, *±*1.04 for rats 207, 208 and 210, and *±*1.50 for rat 214, and the median per-channel standard deviation spans 0.041 to 0.790 across sessions. Amplitudes should be normalized before any cross-subject comparison. Saturation is limited: counting samples at a session’s own extreme value, 3 of 355 sessions exceed 1% and 63 exceed 0.1%. Channels are missing in 22 sessions (21 sessions of rat 210 carry 20 of 32 channels, and session 15 of rat 212 carries only channels 31 and 32).

## Usage Notes

### Access

Both datasets are published on Zenodo as public records with restricted files available on request. Requesters log in to Zenodo and state their name, institution and intended use. The access terms limit use to non-commercial research, prohibit redistribution to third parties and require citation of this article and the dataset. Approved users receive access through their Zenodo account. After download, the file can be checked against the SHA-256 checksum in Table 7.

### Reading the data

The following example selects EDS shift sessions with pupil data and event timestamps and opens one of them:

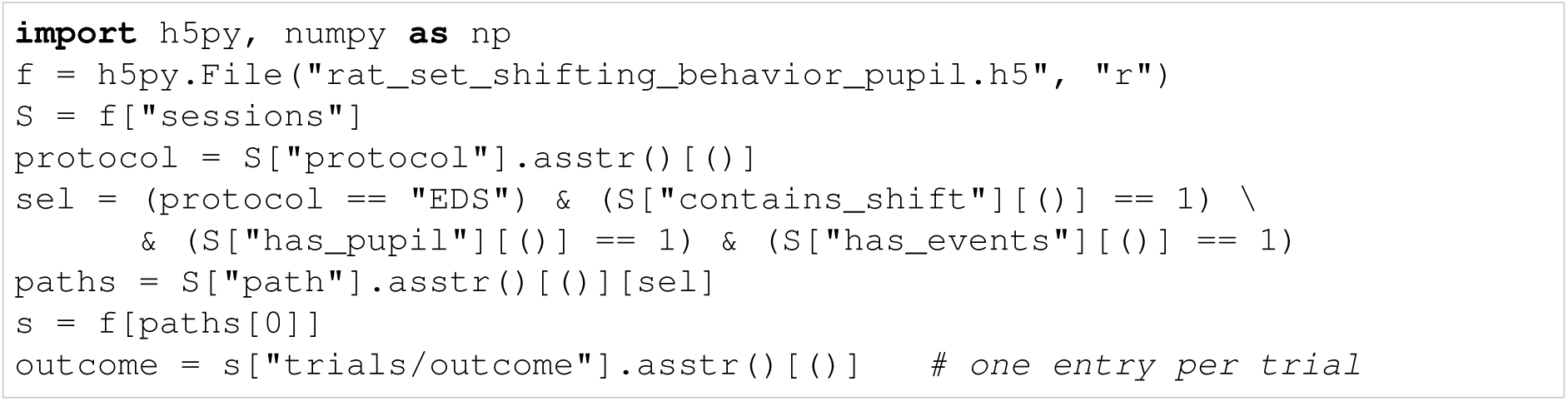

Stimulus onsets are matched to trials, response latencies computed and pupil traces cut around each onset as follows:

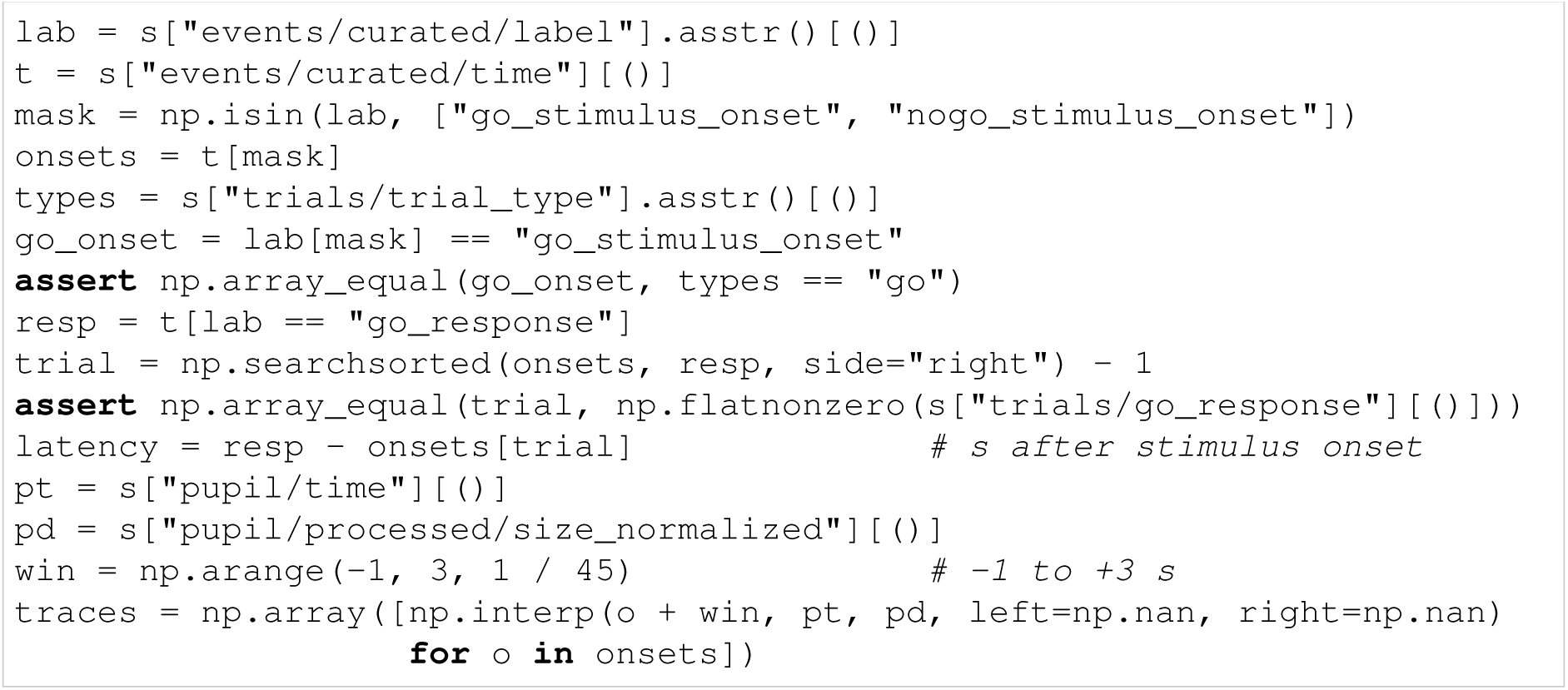

In MATLAB, use `h5read` and `h5readatt` to access the same fields. Use `string(h5read(`*…*)) for text datasets. The two example scripts load one session and plot the pupil response around Go and NoGo onsets.

To find the relevant modality of a trial, use `rewarded_modality` outside shift sessions. In a shift session it is `rewarded_modality` before `stimulus_change_trial`. Starting at that trial, it is the same modality if `protocol` is `IDS` and the other one if it is `EDS`. On every trial the Go stimulus is stimulus A of the relevant modality, so `tone_stimulus` and `grating_stimulus` tell whether the irrelevant stimulus shown with it was A or B.

### Working with the EEG

Each EEG session is a separate file in the EEG record, named by the same subject and session indices as the behavioral record, and its `behavioral_session_path` attribute names the matching session group. For analyses that link stimulus-locked EEG to trial outcomes or shift segments, compare the entire sequence of typed stimulus onsets with `trials/trial_type` before assigning trial indices. Nineteen EEG sessions have no event timestamps. Of the 336 with events, eight have fewer typed onsets than trials: rat 201 session 30, rat 202 sessions 28 and 38, rat 203 session 24, rat 204 sessions 21 and 29, rat 205 session 19 and rat 207 session 17. Available typed events can still identify Go and NoGo onsets where EEG timing is valid. In `sub-210/ses-18`, the typed-onset sequence matches the trials, but the timestamped responses disagree with the trial response flags.

The example below extracts EEG around typed onsets in a session with one timestamp per row. It retains only complete, continuous windows. The 5 ms threshold exceeds the regular sampling intervals in this dataset and detects the four documented gaps.

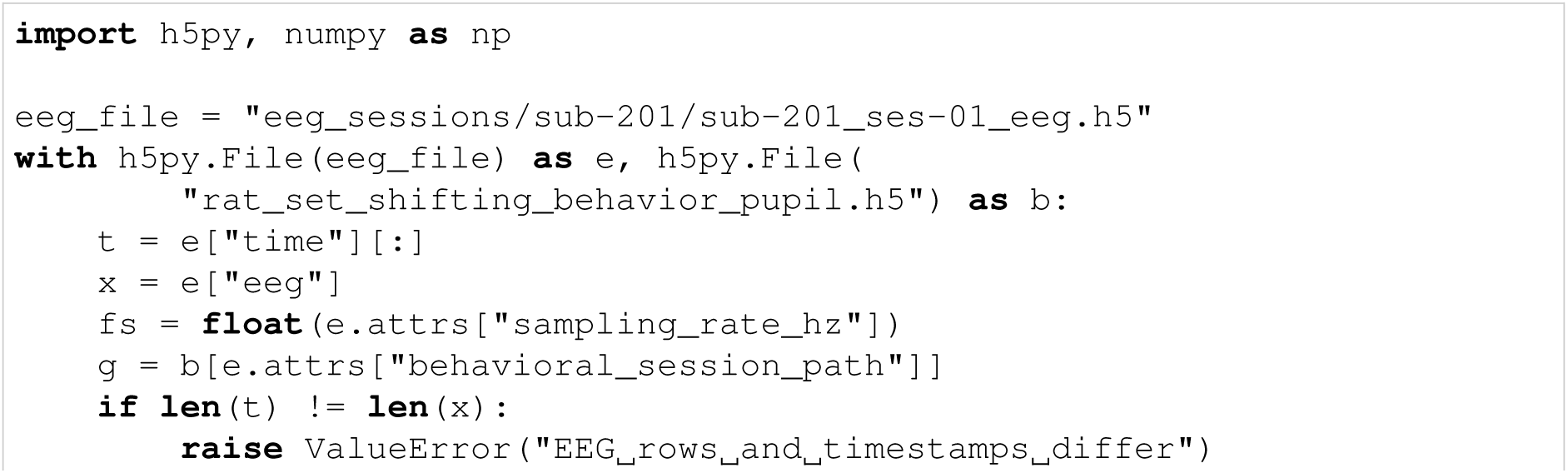
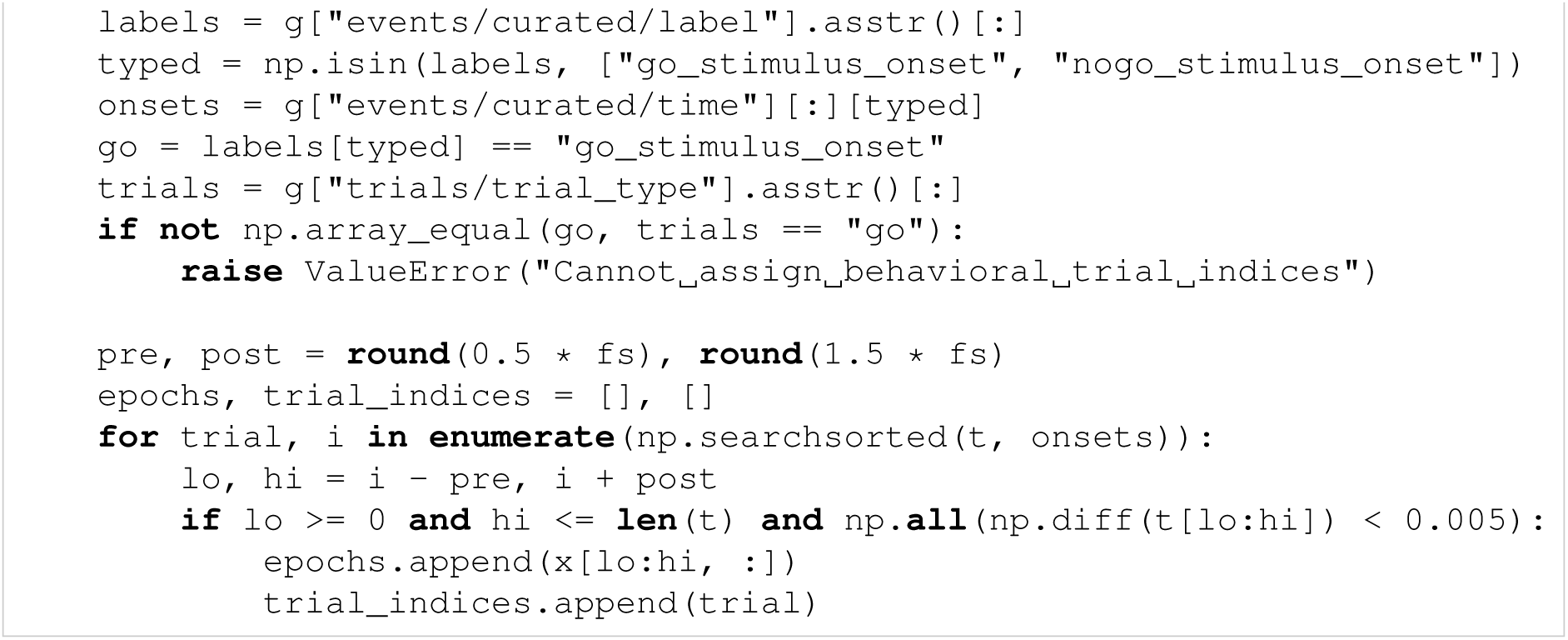

The entries in `trial_indices` index the matching outcomes and `trials/shift_segment` values in the behavioral file. For pupil alignment, check the requested window against the timestamp ranges of both streams.

### Recommendations

- Use the curated events to align pupil data to trials; the recorded events keep every valve pulse and lamp event.
- When counting rewards from the recorded list, leave out the valve pulses that coincide with premature runs, or use the curated `reward` events.
- Use `size_normalized` when comparing rats, because overall pupil size differs between animals.
- Treat locomotion as a possible confound in any pupil analysis, since Go responses are runs.
- Use the segment indices to collect all trials that belong to one shift, across sessions; sort sessions by `session_index`.
- Use `has_pupil` and `has_events` in `/sessions` to select sessions for an analysis.
- Prefer the processed pupil traces; `size_raw` is unfiltered.
- Compare times only within a session; each session has its own clock.
- Read the EEG sampling rate from each file; it is not constant across the dataset.
- Check `line50_ratio` in `sessions_quality`.`csv` and notch-filter the affected sessions before any analysis sensitive to power near 50 Hz.
- Normalize EEG amplitudes before comparing rats, and treat channel index as an arbitrary label: no electrode map exists.

## Data Availability

Zenodo has assigned DOI 10.5281/zenodo.24063325 to the behavior and pupil dataset. The companion EEG dataset has DOI 10.5281/zenodo.24532279. See Usage Notes for access conditions.

## Code Availability

The conversion to HDF5 used Python with NumPy and h5py. Example scripts for Python and MATLAB are part of each Zenodo record.

## Author Contributions

Saeed Garmkhoo and Javad Ebrahimi designed the experiments. All three authors performed the experiments and prepared this manuscript.

## Competing Interests

The authors declare no competing interests.

---

**Supplementary Table S1.** Rats in the dataset. “Shifts” counts shift sessions; “Initial rule” is the rewarded modality of the rat’s first baseline and shift session.

| Rat | EEG implant | Sessions | With pupil | Shifts | Initial rule | Adjusted dates |
|---|---|---|---|---|---|---|
| 101 | no | 14 | 0 | 2 | tone | 2025-05 – 2025-06 |
| 102 | no | 37 | 0 | 4 | visual | 2023-11 – 2024-01 |
| 103 | no | 46 | 42 | 4 | tone | 2021-10 – 2021-12 |
| 104 | no | 37 | 35 | 4 | tone | 2021-10 – 2021-12 |
| 105 | no | 35 | 30 | 4 | visual | 2021-10 – 2021-11 |
| 106 | no | 40 | 39 | 4 | tone | 2022-04 – 2022-06 |
| 107 | no | 17 | 17 | 2 | visual | 2022-04 – 2022-05 |
| 108 | no | 14 | 11 | 2 | visual | 2022-07 – 2022-08 |
| 109 | no | 7 | 6 | 1 | visual | 2022-05 – 2022-06 |
| 110 | no | 44 | 40 | 4 | visual | 2022-05 – 2022-08 |
| 111 | no | 18 | 17 | 2 | tone | 2022-08 |
| 112 | no | 28 | 24 | 3 | visual | 2022-07 – 2022-09 |
| 113 | no | 34 | 31 | 3 | visual | 2022-07 – 2022-09 |
| 114 | no | 9 | 8 | 1 | visual | 2022-10 |
| 115 | no | 5 | 3 | 1 | tone | 2023-02 |
| 116 | no | 39 | 20 | 4 | visual | 2023-02 – 2023-04 |
| 117 | no | 37 | 19 | 4 | visual | 2023-02 – 2023-04 |
| 118 | no | 41 | 19 | 4 | visual | 2023-02 – 2023-04 |
| 119 | no | 40 | 17 | 4 | visual | 2023-02 – 2023-04 |
| 120 | no | 31 | 23 | 4 | visual | 2023-08 – 2023-10 |
| 121 | no | 55 | 30 | 4 | tone | 2023-09 – 2023-11 |
| 122 | no | 36 | 15 | 4 | visual | 2023-09 – 2023-11 |
| 123 | no | 38 | 24 | 4 | visual | 2023-11 – 2023-12 |
| 124 | no | 9 | 1 | 1 | visual | 2023-12 |
| 125 | no | 12 | 2 | 1 | visual | 2023-12 – 2024-01 |
| 126 | no | 16 | 0 | 1 | visual | 2024-04 – 2024-05 |
| 201 | yes | 36 | 26 | 4 | tone | 2025-08 – 2025-10 |
| 202 | yes | 39 | 32 | 4 | tone | 2025-08 – 2025-10 |
| 203 | yes | 42 | 26 | 4 | tone | 2025-09 – 2025-11 |
| 204 | yes | 43 | 32 | 4 | tone | 2025-09 – 2025-11 |
| 205 | yes | 34 | 22 | 4 | tone | 2025-09 – 2025-10 |
| 206 | yes | 23 | 5 | 2 | visual | 2025-01 |
| 207 | yes | 50 | 26 | 4 | visual | 2023-11 – 2024-01 |
| 208 | yes | 24 | 2 | 3 | tone | 2024-04 – 2024-05 |
| 209 | yes | 10 | 0 | 1 | tone | 2024-07 – 2024-08 |
| 210 | yes | 25 | 0 | 2 | visual | 2024-06 – 2024-07 |
| 211 | yes | 9 | 0 | 1 | visual | 2024-07 – 2024-08 |
| 212 | yes | 30 | 0 | 2 | visual | 2024-07 – 2024-08 |
| 213 | yes | 18 | 6 | 2 | visual | 2025-01 |
| 214 | yes | 12 | 7 | 2 | tone | 2025-02 – 2025-03 |
| Total | 14 | 1,134 | 657 | 115 |  | 2021-10 – 2025-11 |

**Supplementary Table S2.** EEG coverage for the 14 implanted rats. “Sessions released” counts the sessions of that rat in the behavior record; “with EEG” those that also appear in the EEG record. The rate shown for rat 207 is the usual within-run rate; sessions 17 and 18 contain gaps. “Shift sessions with EEG” counts sessions in which the stimuli changed; these rats had 39 shifts in total. “With pupil” counts EEG sessions whose behavioral session also carries a pupil trace.

| Rat | Sessions released | With EEG | Coverage | EEG hours | Rate (Hz) | Shift sessions with EEG | With pupil |
|---|---|---|---|---|---|---|---|
| 201 | 36 | 36 | 100% | 18.6 | 325.5208 | 4 | 26 |
| 202 | 39 | 39 | 100% | 21.9 | 325.5208 | 4 | 32 |
| 203 | 42 | 42 | 100% | 21.1 | 325.5208 | 4 | 26 |
| 204 | 43 | 43 | 100% | 26.5 | 325.5208 | 4 | 32 |
| 205 | 34 | 34 | 100% | 17.8 | 325.5208 | 4 | 22 |
| 206 | 23 | 23 | 100% | 14.5 | 325.5208 | 2 | 5 |
| 207 | 50 | 23 | 46% | 13.2 | 320.0000 | 2 | 14 |
| 208 | 24 | 19 | 79% | 16.4 | 325.5208 | 2 | 1 |
| 209 | 10 | 8 | 80% | 4.5 | 325.5208 | 1 | 0 |
| 210 | 25 | 25 | 100% | 16.3 | 325.5208 | 2 | 0 |
| 211 | 9 | 7 | 78% | 4.2 | 325.5208 | 1 | 0 |
| 212 | 30 | 26 | 87% | 14.7 | 325.5208 | 2 | 0 |
| 213 | 18 | 18 | 100% | 6.8 | 325.5208 | 2 | 6 |
| 214 | 12 | 12 | 100% | 7.2 | 325.5208 | 2 | 7 |
| Total | 395 | 355 | 90% | 203.9 |  | 36 | 171 |

## Notes

https://doi.org/10.5281/zenodo.24063325

https://doi.org/10.5281/zenodo.24532279

### Competing Interest Statement

The authors have declared no competing interest.

